# Differential Responses of Red Blood Cells to Static versus Dynamic Mechanical Stress

**DOI:** 10.64898/2026.12.15.773178

**Authors:** Tuna Pesen, Sena Saglam, Aysu Kocaalp, Arda Inanc, Goker Arpag, Bora Akgun

## Abstract

Red blood cells (RBCs) encounter diverse mechanical landscapes, from rapid capillary transit to sustained stagnation in splenic slits. In this study, we investigated the differential impact of static (or sustained) versus dynamic (or repetitive) mechanical stress on RBC deformability using dual-beam optical tweezers. Although cyclic fatigue has received the most attention, our results reveal that the two loading modes cannot be ranked without specifying the basis of comparison. Per loading episode, a sustained 100 s hold costs about three times more deformability than a single dynamic stretch; yet over a matched 100 s of loading, twenty dynamic cycles remove roughly five to six times more deformability than one uninterrupted hold. Through Gaussian Mixture Model (GMM) analysis, we quantified morphological transitions that suggest a rapid shift from an elastic to a plastic state under sustained load. We complement these experiments with coarse-grained simulations of the spectrin–actin membrane skeleton, which reproduce this duality and trace it to a single mechanism: tension relaxes during a hold as junctions rupture, whereas every new cycle restores the peak load. A matched unloaded control confirms that the simulated loss is force-driven rather than a consequence of elapsed time. These findings indicate that the temporal pattern of force application, and not its accumulated duration alone, is a critical determinant of cytoskeletal resilience, providing a biophysical framework for understanding cellular fatigue in pathological microenvironments.

## Introduction

The process by which cells detect and convert mechanical cues into biochemical signals, known as mechanotransduction, remains only partially elucidated^1^. A major reason for this knowledge gap lies in the structural and functional complexity of the cytoskeleton which is a dynamic and anisotropic network primarily composed of actin filaments and microtubules in nucleated cells, and a specialized spectrin-actin hexagonal lattice in red blood cells (RBCs)^2^. Unlike other cells, the RBC cytoskeleton is anchored to the lipid bilayer through transmembrane proteins, creating a structure that must balance extreme resilience with remarkable deformability to survive in the circulatory system.

The RBC cytoskeleton is inherently dynamic, capable of reorganizing itself through the dissociation and re-association of protein linkages in response to external stress^3,4^. This adaptive capacity is governed by both active metabolic processes and passive viscoelastic responses^5^. When subjected to mechanical force, the spectrin network undergoes a “mechanics before chemistry” remodeling process^6^. It has been hypothesized that under external tension, actin and spectrin filaments undergo rapid alignment followed by a slower reorganization of crosslinking nodes^6,7^. Upon stress removal, relaxation occurs through the natural unbinding and rebinding of connections. However, if a stressed link unbinds and the network reorganizes, the original link may not reform; instead, a new, unstressed link forms^3,8^. This redistribution of internal tension causes the shear stress in the skeleton to decrease over time^3^.

An individual RBC traverses the spleen approximately every 200 minutes^9^, where it must squeeze through narrow interendothelial slits (0.25 *µ*m to 1.2 *µ*m in width)^10^. While the general mechanics of RBC deformation under short-term loads have been established,^11,12^ the impact of stress duration and loading mode (static vs. dynamic) on long-term deformability remains a subject of investigation. For instance, while repetitive stretching is known to induce gradual hardening,^13^ long-standing mechanical loads in microfluidic environments have been observed to cause morphological darkening, suggesting more permanent structural alterations^14^.

Despite significant progress, the literature lacks a direct comparison between how the RBC cytoskeleton adapts to repetitive, transient stress (dynamic) versus sustained, prolonged tension (static). Understanding this distinction is vital, as it reflects the different physiological conditions RBCs encounter from rapid capillary transit to potential stagnation in splenic slits. Furthermore, while factors such as temperature and age are known to influence stiffness^15,16^, the role of the mechanical “loading rate” and its coupling with total exposure time is often overlooked.

In this study, we employ dual-beam optical tweezers to investigate the mechanical response of the RBC cytoskeleton under uniaxial stretch-relaxation cycles, specifically comparing the effects of dynamic (repetitive) and static (sustained) loading modes. The protocol was designed so that a single 100 s static episode is matched in duration by twenty 5 s dynamic cycles, which allows the two modes to be compared both per loading episode and per unit time. Because deformability can only be assayed by stretching the cell, each static episode is necessarily followed by one 10 *µ*m/s probe stretch; we quantify and subtract that contribution below. Expanding on our previous characterization of RBC deformability under repetitive cyclic loading^13^, this work introduces a comparative framework in which the two loading modes are ranked explicitly, and on a stated basis of comparison. Our findings reveal that sustained and cyclic loading rank differently depending on whether damage is counted per episode or per unit time, and that a single coarse-grained mechanism accounts for both orderings. Furthermore, by implementing a Gaussian Mixture Model (GMM) analysis, we quantify the morphological transitions and internal density shifts associated with this decay. These results provide new biophysical insights into the formation of non-load-bearing cytoskeletal links, suggesting a rapid shift from an elastic to a plastic state during sustained mechanical stress.

## Materials and Methods

### Collection of Blood Samples

This study was approved by Bogazici University Science and Engineering Fields Human Research Ethics Committee (FMINAREK). Informed consent was obtained from all subjects and/or their legal guardian(s). Three adults volunteered for this study. Blood samples were obtained from the participants’ fingertips using a lancet needle. All methods were performed in accordance with the Declaration of Helsinki.

### Sample Preparation

Whole blood of 0.1 *µ*L was mixed with 1 mL phosphate-buffered saline (PBS) and 100 *µL* bovine serum albumin (BSA) mixed with PBS solution with 1:2 ratio, in an Eppendorf tube. 120 *µ*L of the prepared sample was placed on the microscope slide, which was then covered with a BSA+PBS dried cover glass. Nail polish was used to seal the edges of the cover glass. The BSA+PBS dried cover glass was made by pouring 15 *µ*L BSA+PBS solution on a cover glass and drying it for 15 minutes at 45°C in an incubator. This procedure was carried out to prevent the RBCs from adhering to the cover glass during measurement^17^. All the experiments were completed within 2 hours after blood collection and carried out at room temperature.

### Experiment and Analysis

All the experiments were conducted with commercial optical tweezers (Zeiss PALM Micro Tweezers) with the laser wavelength of 1064 nm and the laser power of 800 mW behind the objective. We used Objective EC “Plan-Neofluar” 100x/1.3 Oil Iris M27 with a numerical aperture of 1.3 and transmittance of about 50% at 1064 nm laser wavelength. Due to the transmittance value of the objective in the sample back focal plane, the power of each laser trap was calculated at 200 mW. The experiments were set with the determined parameters (velocity, direction of the trap movement, power of the traps and experiment duration) on the user interface of the tweezers, and the experiments were performed by the tweezers automatically. Table 1 shows the experimental parameters used in our experiments.

**Table 1.** The stretching speed and the time duration per cycle for each experiment groups namely; Exp.1, Exp.2, Exp.3, and Exp.4. The dynamic stretching contains the three groups: Exp.1-3, the static stretching only contains Exp.4.

|  | **Exp.1** | **Exp.2** | **Exp.3** | **Exp.4** |
|---|---|---|---|---|
| **Stretching Speed** | 8 *μ*m/s | 10 *μ*m/s | 12 *μ*m/s | - |
| **Experiment Duration** | 5 s | 5 s | 5 s | 100 s |
| **Number of Cycle** | 20 | 20 | 20 | 4 |

In the dynamic stretching experiments, each cell was initially trapped using two optical traps with a separation distance of 5 *µ*m to establish a standardized starting condition. Once the experiment began, one of the traps was moved along the cell’s longitudinal axis at a constant speed (either 8 *µ*m/s, 10 *µ*m/s, or 12 *µ*m/s), while the other trap remained stationary. The total duration of each experiment was set to 5 seconds for all the groups to eliminate potential artifacts from laser-induced heating. During the first second, the cell was stretched to its maximum extension and subsequently escaped from the moving trap. In the remaining 4 seconds, the cell underwent complete relaxation. Throughout this period, time-lapse images of the cell were captured at a rate of 0.1 frames per second (fps).

In the static stretching experiments, the cell was trapped between two optical traps set at the maximum separation the cell could sustain, typically between 7 *µ*m and 8 *µ*m, depending on individual cell size. This configuration defined the initial condition as the maximally stretched state. Following this setup, the traps remained stationary for the entire duration of the experiment. The cell was held in this stretched condition for 100 s, during which images were recorded at a frame rate of 0.1 fps. To assess the deformability of the cells, we stretched the cells with 10 *µ*m/s before and after each static stretching (see Supplementary Information Fig. S1).

## Results

We measured and analyzed 90 cells in the dynamic stretching group equally shared by 8*µm/s*, 10*µm/s* and 12*µm/s* data groups, and, 32 RBCs in the static stretching group. To assess the change in mechanical response of RBCs under applied mechanical load, we defined deformability index,^13,18^ DI, in Eq. 1:

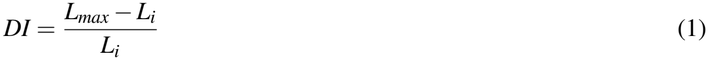

The DI analysis demonstrated that the cytoskeletal response varied depending on the nature of the applied mechanical stress which are static or dynamic stretching. As shown in Fig.1, deformability declined in both groups (see also Supplementary Information, Fig.S1), but the comparison depends on the quantity against which the decline is normalised, and the two normalisations point in opposite directions.

**Figure 1.**
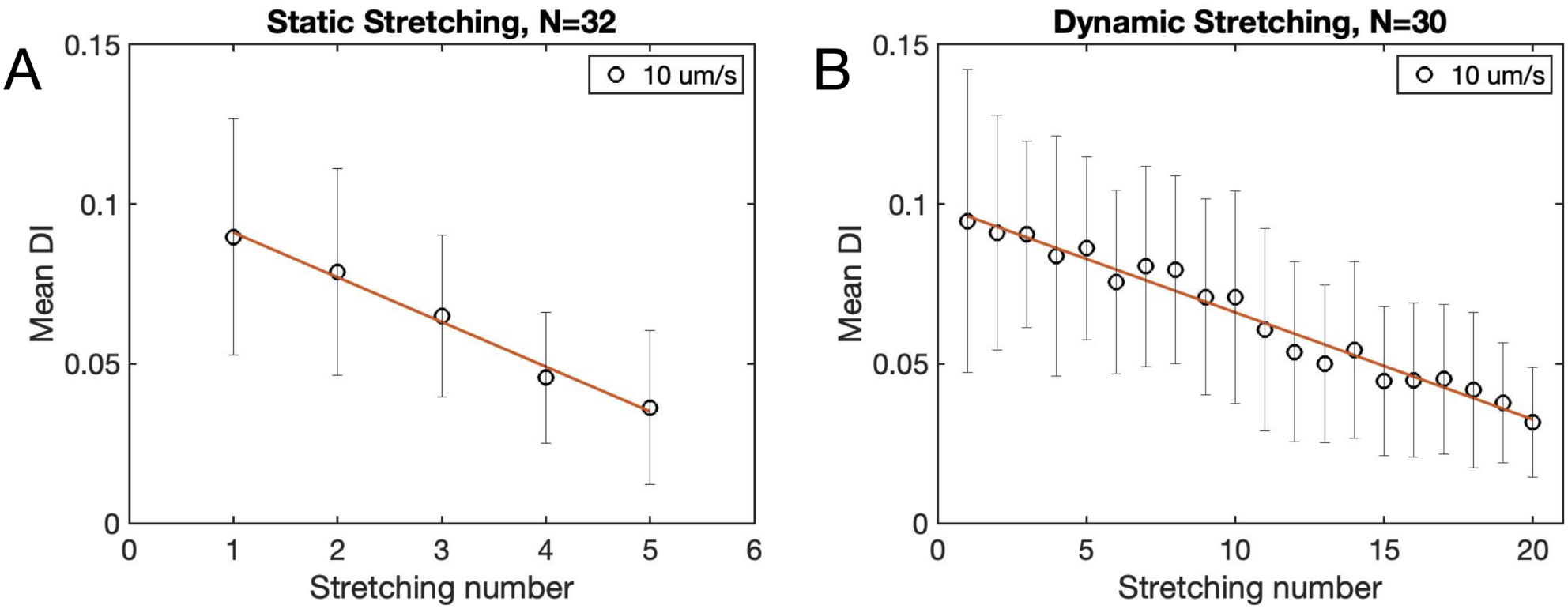
The effects of a) static and b) dynamic stretching on cytoskeleton. The slope and R-squared value of the linear fit line are for (a) -0.014 & 0.98, for (b) -0.0034 & 0.96, respectively. Note that the horizontal axes count loading events of different length: one static episode holds the cell for 100 s, whereas one dynamic stretch loads it for ≈ 1 s, so the two slopes are directly comparable per episode but not per unit time. Error bars show the standard deviation across cells at each stretching number (N = 32 static, N = 30 dynamic).In both panels the escape speed is assessed from a 10 *µ*m/s stretch, which is why the legends of the two panels agree.

Per loading episode, sustained stretching was the more damaging: DI fell by 0.014 per static episode against 0.0033 per dynamic stretch, a difference of 0.011 (95% CI [0.0063, 0.0152], *P* = 2.9 × 10^*−*5^; Welch’s *t*-test on per-cell decline rates, *n* = 32 and 90 cells). Initial DI did not differ between the groups. Part of this decline is contributed by the measurement itself, since DI can only be assessed by stretching the cell at 10 *µ*m/s, so that each static episode is necessarily accompanied by one dynamic stretch. Subtracting one stretch’s worth of decline (0.0034) leaves ≈ 0.0106 attributable to the 100 s hold, still about three times the cost of a single stretch.

Per unit time the ordering reverses. The protocol was designed so that one 100 s static episode is matched in duration by twenty 5 s dynamic cycles. Over that matched 100 s block the dynamic protocol cost 0.068 DI units, against 0.014 (or ≈ 0.011 after the probe correction) for the static one: repeated stretching removed roughly five to six times more deformability than an uninterrupted hold of the same length. Both corrections above act in the same direction, so this reversal is conservative.

The results showed that in the dynamic stretching group, there is a dependency of DI and t_*s*_ on the stretching speed of the cells. Figure 2a revealed that deformability of the cell depending on the stretching speed. Among the data groups, the cells stretched at 8 *µ*m/s speed revealed higher deformability index starting from the 1^*st*^ to 20^*th*^ stretching number compare to the groups 10 *µ*m/s and 12 *µ*m/s groups (see Fig.2). This finding indicates that RBCs can be deformed more relatively at low stretching speed. The inverse relationship between the stretching speed and the DI may be a sign of the protective mechanism of the cytoskeleton against applied mechanical stress.

**Figure 2.**
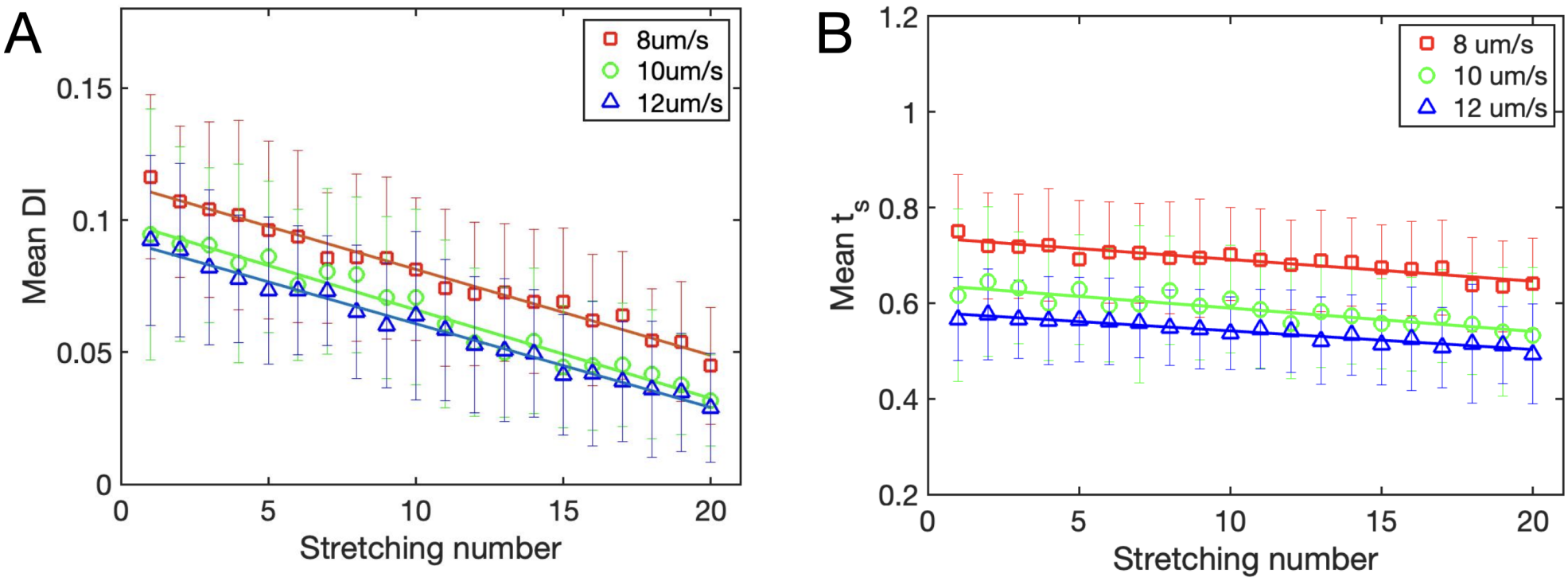
a) Deformability index graph for each speed group. Slope of the fit lines corresponding to the data groups namely 8 *µ*m/s, 10 *µ*m/s and 12 *µ*m/s are -0.0033, -0.0034 and -0.0032, respectively. b) Mean stretching time (*t*_*s*_) graph for each speed group. Slope of the fit lines corresponding to the data groups namely 8 *µ*m/s, 10 *µ*m/s and 12 *µ*m/s are -0.0046, -0.0049, -0.0039, respectively. Error bars show the standard deviation across cells at each stretching number (N = 30 for each speed group).

Similarly, the stretching time, t_*s*_, indicated the same dependency on the stretching speed. As can be seen in Fig.2b, t_*s*_ is maximum at the lowest stretching speed, which is 8 *µ*m/s. Physiological deformation of RBCs is known to occur within 1 s^17^. As we consider the initial conditions (the first stretching) in the data in Fig.2b, t_*s*_ is very close to 1 s in 8 *µ*m/s group. On the other hand, the groups 10 *µ*m/s and 12 *µ*m/s revealed approximately 0.5 s, that is dropped almost by half. The escape speed was defined, using the cell’s maximum stretched length (see Supplementary Information, Fig.S2), with the following formula^13^:

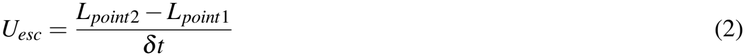

where *L*_*point*2_ is the axial diameter of the maximum stretched RBC corresponding to point p2 and *L*_*point*1_ is the axial length of the RBC corresponding to point p1 in the Supplementary Information Fig.S2 and, *δt* is the time interval between these two points. We compared *u*_*esc*_ (Eq. 2) in static and dynamic groups in Fig.3. According to the data the escape speed decreases more steeply in the static group compared to the dynamic group, again when counted per stretching number rather than per unit time. By applying the Gaussian Mixture Model (GMM) to the RBC images, we quantified changes in the morphology of the cells. As demonstrated in Fig.4 the grayscale intensity value over the whole RBC changes after being exposed to stretching. According to the figure, the location and the number of the Gaussian fits change. This finding is compatible with the observation that the center of the RBCs becomes whiter and some dark areas were developed on the cells’ images. The RBC images given in Fig.4 can be seen in Fig.5 in more detail. The morphological change of the cells shown in Fig.4 was quantified by calculating circularity index and the eccentricity as given in Fig.5 We further analyzed the change in circularity and eccentricity depending on the stretching number, in the case of static stretching, using the following formulae^19^:

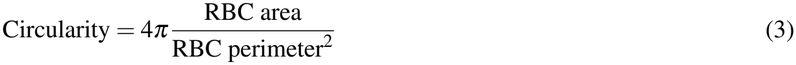

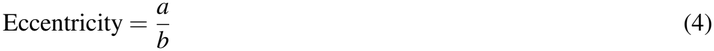

where, *a* is the maximum length and *b* is the minimum length of the RBC in the relaxed state (see Fig.5). Note that *a/b* as defined in Eq. 4 is the aspect (axial) ratio of the cell: it equals unity for a circular outline and increases with elongation, without an upper bound. We retain the term *eccentricity* for this ratio throughout, but it should not be confused with the conic eccentricity 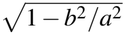, which is instead bounded between zero and one. The dependency of circularity and eccentricity is given in Fig.6.

**Figure 3.**
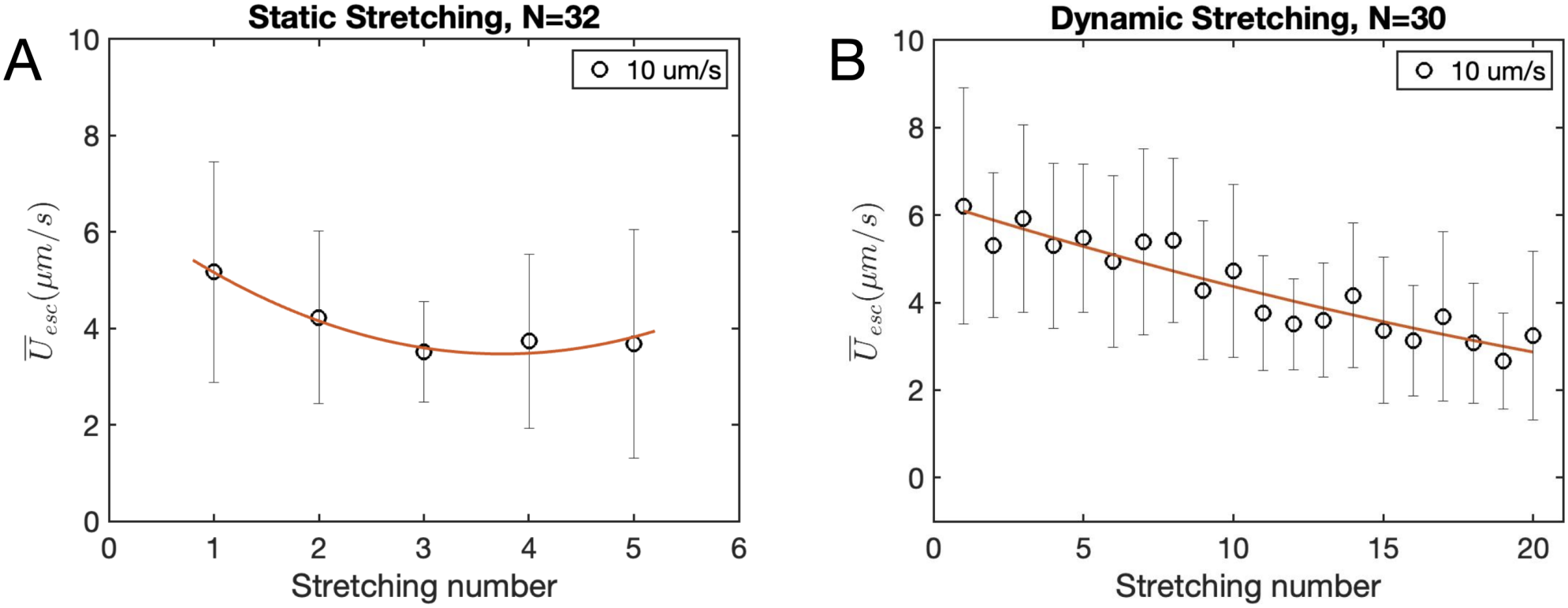
a) Mean escape speed under static mechanical load (*N* = 32 cells), where the R-squared value of the second order polynomial fit is 0.94; the fit parameters are a=0.22, b=-1.68, c=6.62. b) Mean escape speed under dynamic mechanical load at 10 *µ*m/s (*N* = 30 cells), where the R-squared value of the polynomial fit is 0.87. In both panels the escape speed is assessed from a 10 *µ*m/s stretch, which is why the legends of the two panels agree.

**Figure 4.**
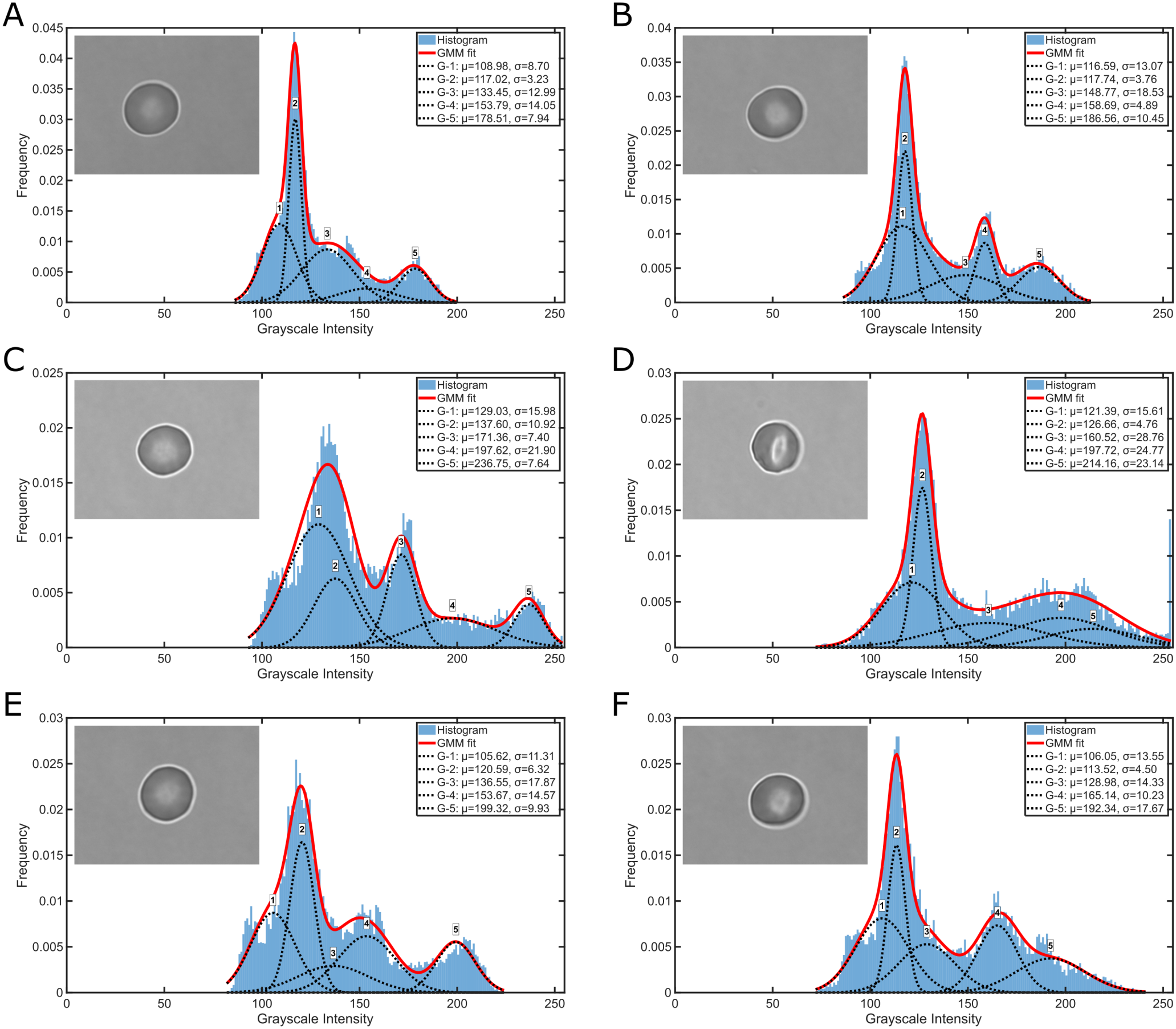
GMM analysis of the selected three RBCs exposed to static stretching. a),c),e) the initial images of the RBCs and the corresponding GMM fits, b),d),f) the images of RBCs after 4-times statically being stretched and the corresponding GMM fits.

**Figure 5.**
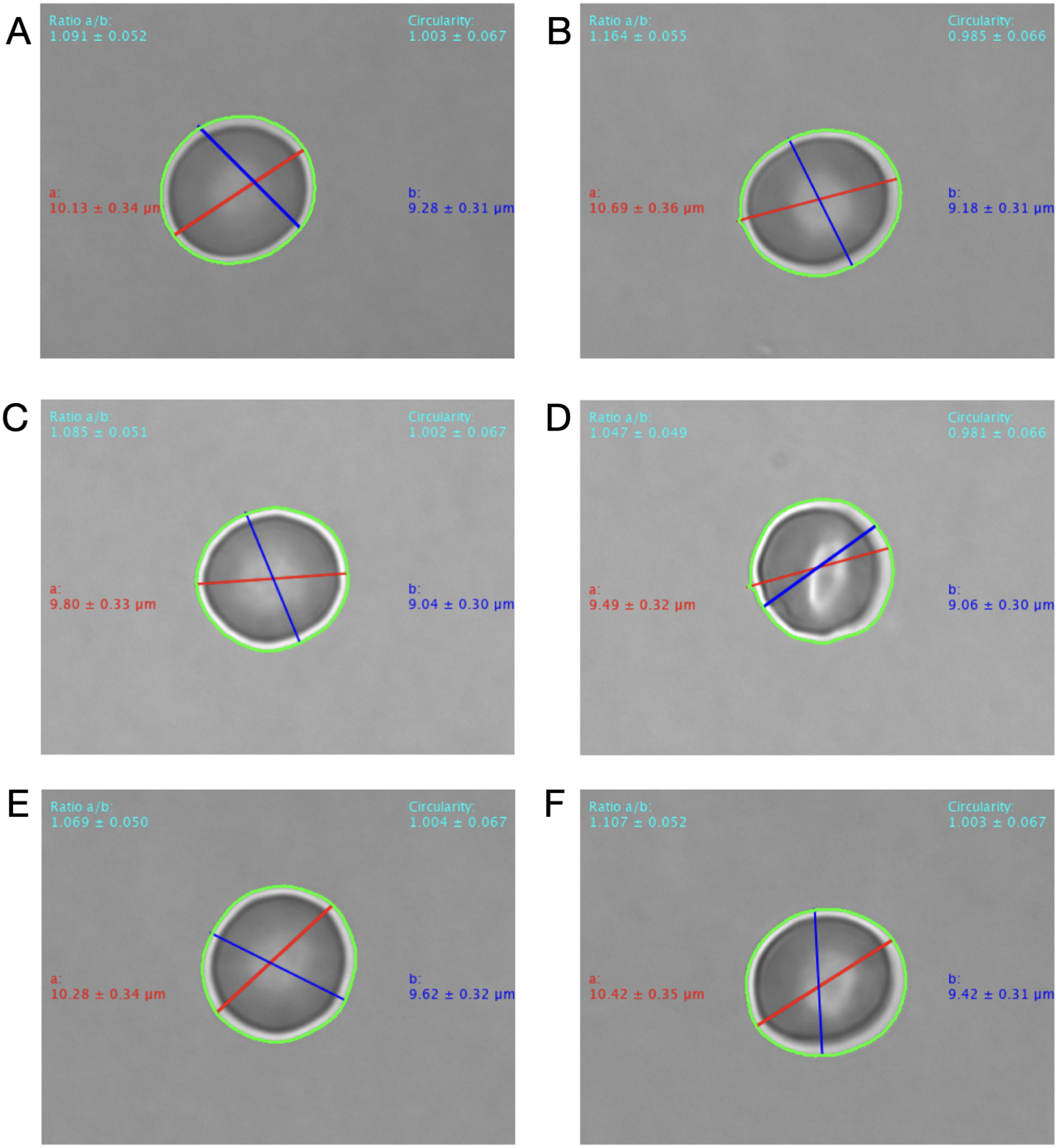
Circularity and eccentricity (a/b ratio) of the cells a),c),e) before stretching and b),d),f) after being exposed to 4 times static stretching.

**Figure 6.**
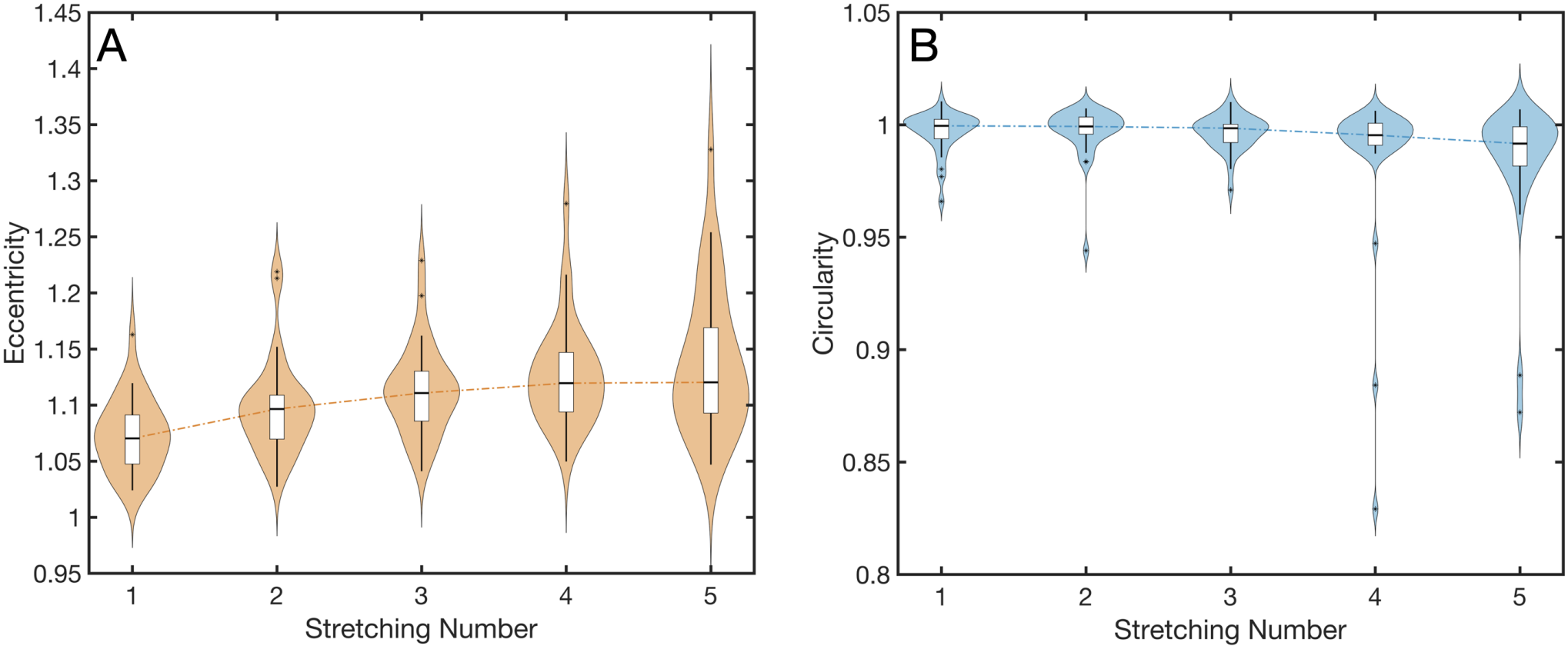
a) Change in eccentricity of the cells b) change in circularity of the cells with increasing number of static stretching cycle.

According to Fig.6 eccentricity increases, while the circularity (Eq. 3) decreases with increasing static stretching cycle. In this data group, cells went through a dramatic change in morphology as can be seen in Supplementary Information, Fig.S3.

## Simulation

### Computational model of the red blood cell membrane skeleton

Coarse-grained Brownian-dynamics simulations were carried out in two dimensions using *Cytosim*^20^, following the crosslinked cytoskeletal network framework of Belmonte et al.^21^ All quantities are expressed in units of *µ*m, pN and s, with thermal energy *k*_B_*T* = 4.2 × 10^*−*3^ pN *· µ*m, an integration time step of 2 ×10^*−*3^ s and a medium viscosity of 0.5 pN*·*s *µ*m^*−*2^. To reproduce the native architecture of the erythrocyte membrane skeleton, the network was built as an ordered hexagonal (triangular) lattice rather than a random mesh: actin junctional complexes were placed on the nodes of a triangular lattice (lattice constant *a* = 0.6 *µ*m, disc radius *R* = 5 *µ*m; 253 nodes, 702 edges, each node having six neighbours), and spectrin tetramers were modelled as the edges connecting adjacent nodes. Actin nodes were represented as short, stiff filaments (length 0.12 *µ*m, flexural rigidity 0.075 pN*·µ*m^2^, segmentation 0.05 *µ*m), whereas spectrin tetramers were modelled as long, highly flexible entropic filaments (rigidity 10^*−*3^ pN*·µ*m^2^, segmentation 0.1 *µ*m). Node–edge connectivity was enforced by junctional crosslinkers that bind *selectively* between spectrin and actin (via a binding key, mimicking the protein 4.1R/adducin complex), with a binding rate of 20 s^*−*1^, binding range 0.15 *µ*m, connector stiffness 100 pN *µ*m^*−*1^ and rest length 0.06 *µ*m. The lattice was first equilibrated with stable junctions (unbinding rate 5×10^*−*3^ s^*−*1^) during a constrained anchoring phase followed by free relaxation, yielding a fully percolated network (99.8% of the components in a single connected cluster; mean coordination ≈ 6 spectrin per node, matching the physiological value).

Uniaxial stretch–relaxation was imposed through a custom affine force field (`SpaceForce`), in which every vertex is elastically tethered (tether stiffness 12 pN *µ*m^*−*1^) to a rest configuration scaled along a single axis by a stretch factor *λ* : during the stretch phase the network is drawn toward *λ* = 1.8 (disc*→*ellipse), and during the relaxation phase toward *λ* = 1 (recoil to the circular rest shape), reproducing the two-sided optical-tweezer loading without fragmenting the network. Junction unbinding followed a force-sensitive slip-bond law, *k*_off_(*F*) = *k*_0_ exp(*F/F*_0_), with a rest-state rate *k*_0_ = 1×10^*−*3^ s^*−*1^ (rest bond lifetime *τ*_bond_ = 1*/k*_0_ ≈ 1000 s) and a characteristic unbinding force *F*_0_ = 1.5 pN, so that junctions are effectively stable at rest yet rupture readily under load and re-form stochastically (through fast diffusion) during relaxation. This rest rate was set by requiring that an unloaded control network remain stable over the full duration of the longest (static) protocol; a faster rest turnover made a network that had never been stretched lose most of its junctions within 100 s, which is unphysiological. The network was subjected to 20 successive stretch–relaxation cycles, each initialised from the end state of the previous cycle. Stretch *speed* was varied by scaling the number of integration steps spent in the loaded (stretched) phase per cycle, so that the time under load is inversely proportional to the imposed speed (*t*_load_ ∝ 1*/v*); speeds were sampled over the experimental range (8, 10, 12 *µ*ms^*−*1^) and, more broadly, across a physiologically meaningful window (2–40 *µ*ms^*−*1^), with *n* = 3 independent, seed-matched replicates per condition. In addition to this cyclic protocol, a *static* protocol reproduced the sustained-stretch experiments: the network was ramped to *λ* = 1.8 over ≈ 1 s, held at fixed *λ* = 1.8 for 100 s, released to *λ* = 1 and allowed to recover for 20 s, repeated over five episodes. We ran five episodes rather than the four applied experimentally, so that the trend could be followed one episode beyond the measured range; because every result is reported episode by episode, the experimentally matched point (episode four) can be read directly from the figures. Because a sustained hold exposes the network to a much longer elapsed time than a dynamic run does, we also ran a *matched unloaded control*: an identical simulation, of the same duration and with the same kinetics, in which the grip was never engaged (*λ* = 1 throughout). The static protocol and its control were each run as a single realisation at the same random seed, so that they are seed-matched to one another; unlike the speed series they are not replicated, which we note as a limitation. At the end of every relaxation phase the spectrin–actin pair bound by each junction was recorded, and bond remodelling was quantified as the fraction of *original junctions retained*: the proportion of junctions still bound to the same spectrin–actin pair as in cycle 0. Because unbound crosslinkers are re-randomised before re-binding, this measure reports predominantly which of the original junctions were never ruptured, rather than molecular re-attachment at the identical site. Rather than the cell-scale deformability index used experimentally (an emergent, whole-cell quantity that a two-dimensional skeleton model does not reproduce reliably), we adopted this junction-level retention as the observable most directly coupled to the force-driven bond reorganisation that underlies the measured loss of deformability.

Two further observables are used below. The first is the connectivity of the load-bearing network: because a spectrin tetramer can transmit tension only while it is attached at *both* ends, we keep only the doubly-attached tetramers, treat each as an edge between its two actin nodes, and report the largest connected component of the resulting graph as a fraction of the 253 actin nodes. The second normalises damage by exposure to force rather than by the number of loading events, as an effective first-order damage rate

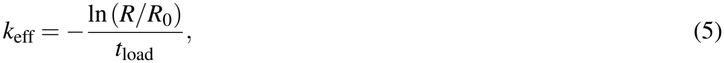

that is, the rate constant a single exponential decay would require in order to leave a retention *R* after *t*_load_ seconds under tension, with *R*_0_ the retention at cycle 0. It is obtained algebraically from each measured point rather than fitted across points, and it is evaluated for each protocol separately.

### Repeated stretching progressively and irreversibly remodels the junctional network

Equilibration of the hexagonal model produced a single, fully percolated network (mean coordination ≈ 6 spectrin per actin node; 99.8% of components in one connected cluster; Figure 7), reproducing the native connectivity of the erythrocyte skeleton. Under the affine grip the network deformed cohesively along a single axis, transforming reversibly between a disc at rest and an ellipse under load, without fragmentation (Figure 8; see also the supplementary animation).

**Figure 7.**
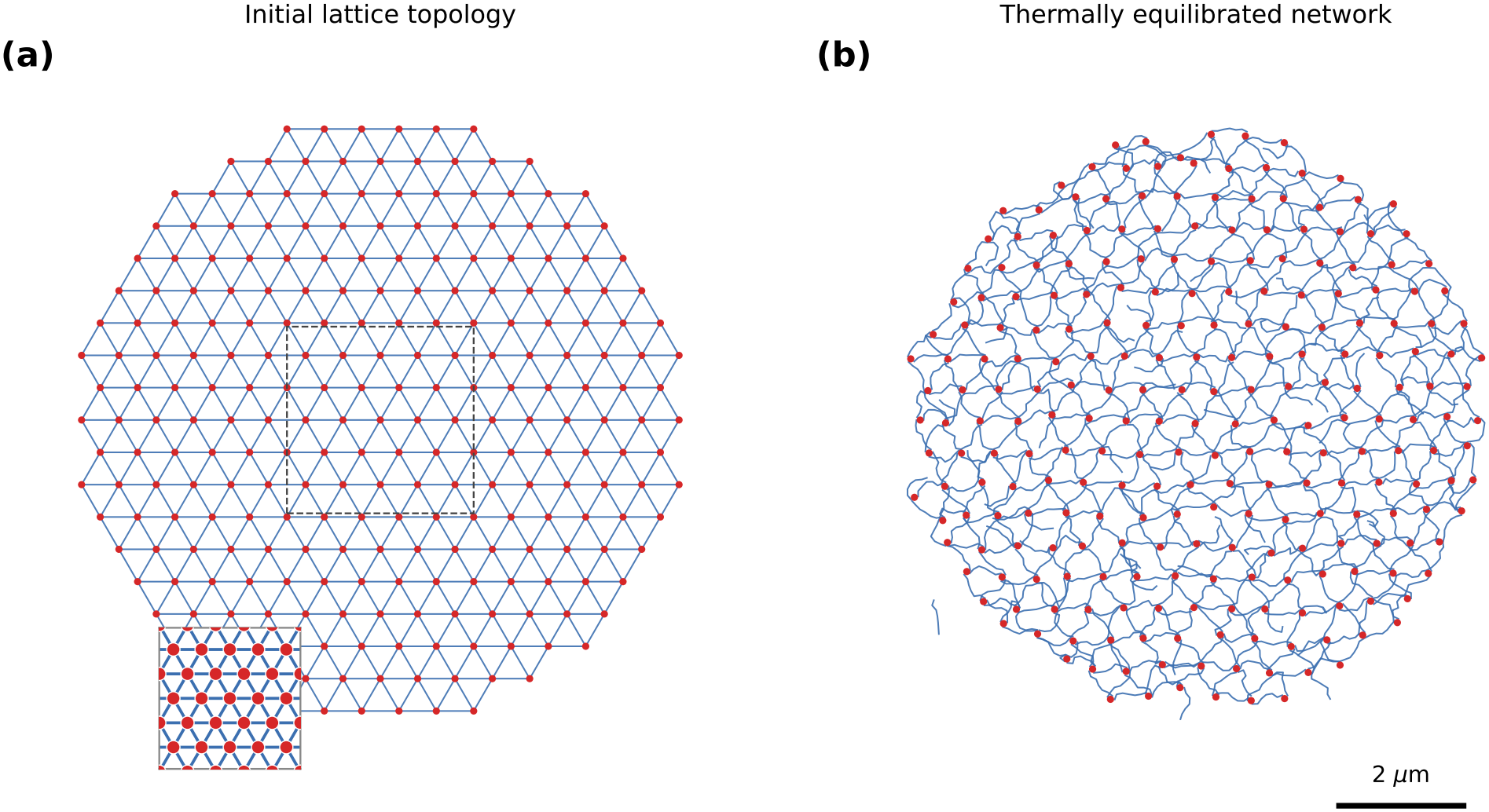
Ordered hexagonal model of the erythrocyte membrane skeleton. Actin junctional complexes (red) occupy the nodes of a triangular lattice and spectrin tetramers (blue) form the edges between adjacent nodes, giving each node six neighbours. **(a)** As-defined initial topology: the 253 nodes and 702 edges form a single, fully percolated network (99.8% of components in one connected cluster). Inset: magnified view of the dashed region, showing the six-fold coordination of a junctional node. **(b)** The same network after thermal equilibration; because the spectrin tetramers are modelled as highly flexible entropic filaments (persistence length ≈0.24 *µ*m, well below their 0.6 *µ*m contour length), the edges adopt slack, undulating configurations, as expected for physiological spectrin. Scale bar, 2 *µ*m.

**Figure 8.**
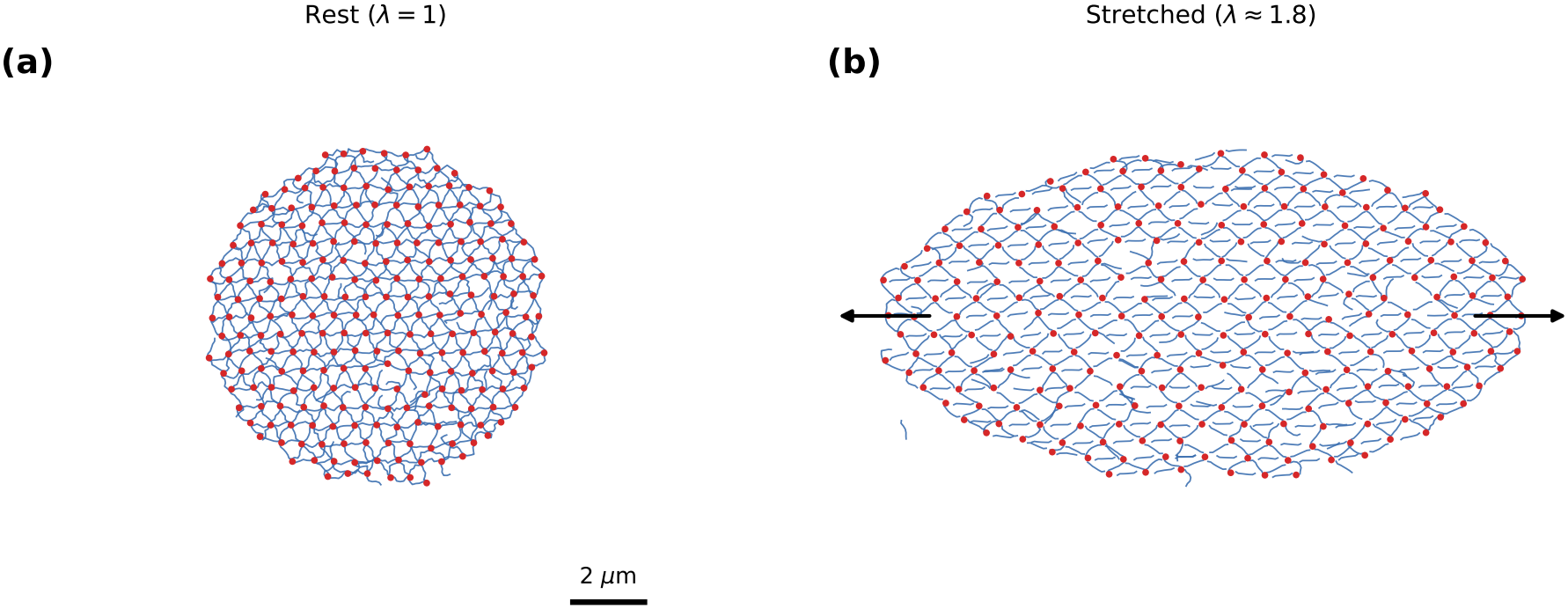
Uniaxial stretch–relaxation of the membrane-skeleton model. Representative configurations of the hexagonal network **(a)** at rest (*λ* = 1, circular) and **(b)** at maximal load (*λ ≈* 1.8), showing the cohesive single-axis deformation imposed by the affine grip: the network elongates along the stretch axis (arrows) and contracts transversely, transforming reversibly between a disc and an ellipse without fragmentation. Actin junctional nodes are shown in red and spectrin tetramers in blue. Scale bar, 2 *µ*m.

To probe how cyclic loading reshapes the skeleton, we subjected the network to 20 successive stretch–relaxation cycles and, at the end of each relaxation, measured the fraction of junctions still bound to their original (cycle-0) spectrin–actin partner (*retention*).

Although the total number of bound junctions stayed essentially constant and the overall shape recovered after each cycle, retention of the *original* connectivity decayed monotonically and irreversibly, from ≈ 87% after the first cycle to ≈ 55% by cycle 20 at a representative stretch speed of 10 *µ*ms^*−*1^ (Figure 9).

**Figure 9.**
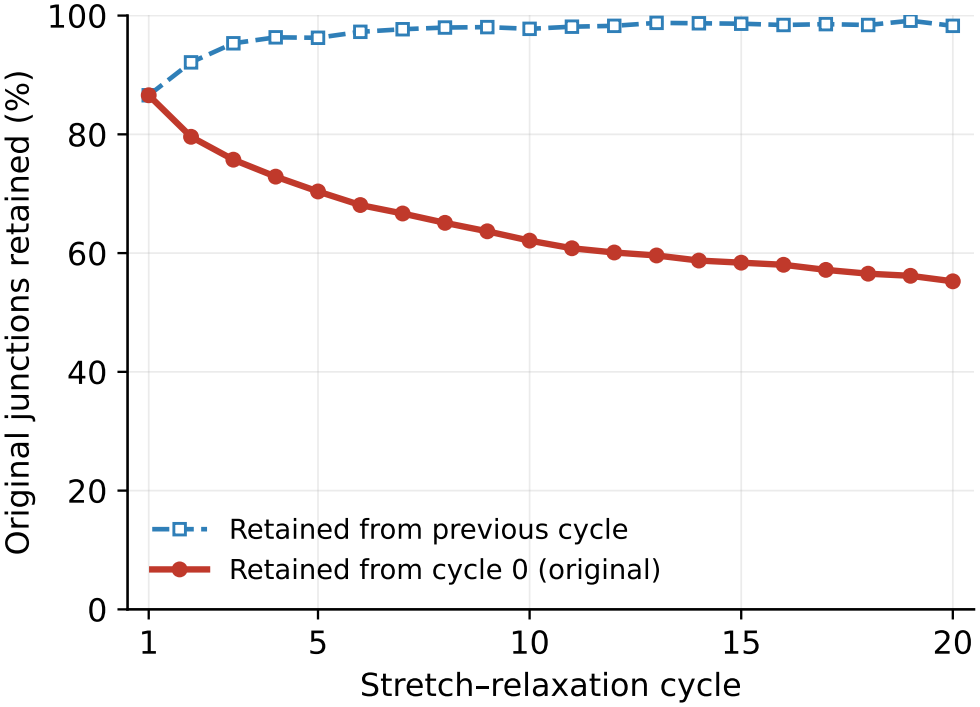
Repeated stretching progressively and irreversibly remodels the junctional network. Fraction of junctions bound to their original (cycle-0) spectrin–actin partner (red) and to their partner from the immediately preceding cycle (blue) over 20 stretch–relaxation cycles, at a representative stretch speed of 10 *µ*ms^*−*1^. Retention of the original partners decays monotonically and irreversibly from ≈87% to ≈55%, whereas ≈98% of junctions are retained from one cycle to the next: the network changes very little between consecutive cycles, yet its original identity drifts steadily away.

Notably, each individual cycle preserved ≈ 98% of the junctions present at the preceding step, yet the network’s original identity was progressively and permanently lost. Repeated mechanical loading therefore does not destroy the skeleton abruptly: it removes original junctions a few at a time, and because an unbound crosslinker is re-randomised before it re-binds, the junction that re-forms is a different molecule from the one that ruptured. The spectrin tetramer usually re-connects to the same actin nodes it was already adjacent to, so the topology is largely preserved while the original, load-bearing links are steadily replaced by new, initially unstressed ones. This provides a direct, quantitative correlate of the progressive cytoskeletal reconfiguration inferred from the optical-tweezer experiments.

### Slower stretching drives more remodelling than faster stretching

Because stretch speed sets the time the network spends under load per cycle (*t*_load_ ∝ 1*/v*), we asked whether the rate of deformation controls the extent of remodelling. Across the experimental range (8, 10, 12 *µ*ms^*−*1^; *n* = 3 seed-matched replicates), retention increased monotonically with speed and the ordering was consistent at every cycle (e.g. at cycle 3, 75.2*±*0.2%, 76.2*±*1.3% and 77.8*±*0.9% for 8, 10 and 12 *µ*ms^*−*1^, respectively; by cycle 20, 53.8*±*1.0%, 55.7*±*1.7% and 59.0*±*1.9%). Extending the analysis to a broader, physiologically meaningful window (2–40 *µ*ms^*−*1^; *n* = 3) revealed a clear dose–response relationship as shown in Figure 10a: retention at cycle 5 rose from 59.5*±*0.4% at 2 *µ*ms^*−*1^ to 78.1*±*0.7% at 40 *µ*ms^*−*1^, and the ordering was preserved out to cycle 20 (41.8*±*1.0% vs. 66.2*±*0.1%).

**Figure 10.**
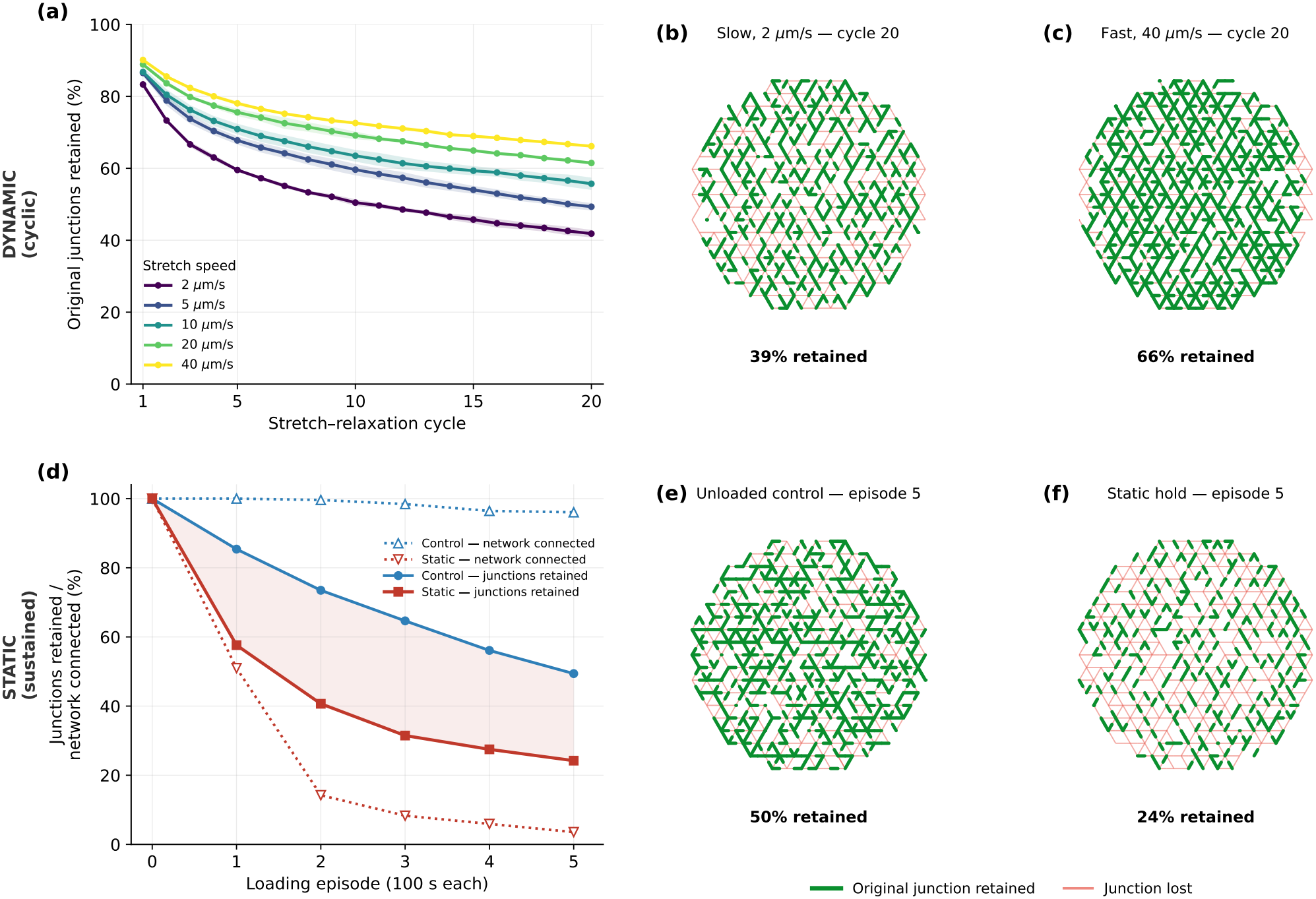
The two loading protocols in the same representation. In each row the left panel is the quantitative dose–response of that protocol and the right pair shows the spatial state of its two limiting conditions; half-edges are coloured green where the junction still binds its original (cycle-0) actin partner and red where that junction has been lost. **(a–c)** Dynamic (cyclic) loading, whose limiting conditions are slow and fast. **(a)** Retention against stretch–relaxation cycle for speeds spanning 2–40 *µ*m s^*−*1^; each curve is the mean of *n* = 3 seed-matched replicates and the band around it is *±*1 s.d. **(b**,**c)** Maps after twenty cycles at 2 *µ*m s^*−*1^ (≈ 39% retained) and 40 *µ*m s^*−*1^ (≈ 66%). **(d–f)** Static (sustained) loading, whose limiting conditions are loaded and never loaded. **(d)** Two observables against loading episode: the fraction of original junctions retained (solid lines, filled markers) and the largest connected cluster of doubly-attached, load-bearing tetramers (dotted lines, open markers), for the static hold and for the matched unloaded control; both start at 100% at episode 0. In the control the two measures diverge (molecular identity turns over to 49.4% while the network remains 96.0% connected), so the resting skeleton is structurally intact and only its constituent molecules are exchanged. Under load both fall together, to 24.2% and 3.6%. The shaded band in **(d)** is not an error band: it spans the gap between the two *retention* curves, i.e. the excess loss attributable to the applied force (25–33 percentage points at every episode), since duration, kinetics and network are matched between hold and control. **(e**,**f)** Maps after five episodes for the control (≈ 50% retained) and the static hold (≈ 24%). The speed series is *n* = 3; the static protocol and its control are single realisations at one matched seed, so no error bands are available in the lower row.

In other words, *faster* stretching preserves more of the original wiring, whereas *slower*, more sustained loading gives force-sensitive bonds more time to rupture and be replaced, producing greater remodelling.

Mapping which junctions retain their original partners versus which have been lost after twenty cycles (Figure 10b,c) provides a spatial correlate of this effect: in the slowly stretched network the majority of junctions have been replaced (red), whereas the fast-stretched network preserves markedly more of its original connectivity (green).

Because a spectrin tetramer can transmit tension only while it remains attached at both ends, the loss of individual junctions has a disproportionate effect on the connectivity of the skeleton as a whole, which we quantify as the largest connected component of the load-bearing network defined above. At cycle 20 that component held 12.0*±*3.7% at 2 *µ*ms^*−*1^ but 90.0*±*1.9% at 40 *µ*ms^*−*1^ (*n* = 3), the number of load-bearing tetramers falling from ≈ 620 initially to 179 and 319 respectively (Figure 11a). The rate dependence is thus far more pronounced in connectivity than in junction retention (41.8% against 66.2% for the same two speeds), and it is not gradual: the largest cluster changes steeply between 10 and 20 *µ*ms^*−*1^ (32.5 *±* 9.4% against 88.7*±*2.1%), with the largest seed-to-seed scatter at the intermediate speeds, as expected near a connectivity threshold rather than along a smooth decline. Slow loading therefore does not merely replace more junctions than fast loading: it breaks the skeleton into disconnected fragments, whereas fast loading leaves it essentially whole (Figure 11b,c). This threshold coincides with the bond percolation transition of the underlying lattice. Because each spectrin tetramer is a bond of a triangular lattice, whose critical bond occupation probability is known exactly^22^ as *p*_*c*_ = 2 sin(*π/*18) = 0.347, the load-bearing fraction at cycle 20, rising from *p* = 0.25 at 2 *µ*ms^*−*1^ to *p* = 0.45 at 40 *µ*ms^*−*1^, crosses *p*_*c*_ between 10 *µ*ms^*−*1^ (*p* = 0.346) and 20 *µ*ms^*−*1^ (*p* = 0.395), exactly where the largest cluster jumps. The scatter noted above is correspondingly largest at the two speeds nearest *p*_*c*_, as expected for critical fluctuations. We stress that this is a topological property of the junctional network rather than a mechanical prediction, for the reason discussed with the static protocol below.

**Figure 11.**
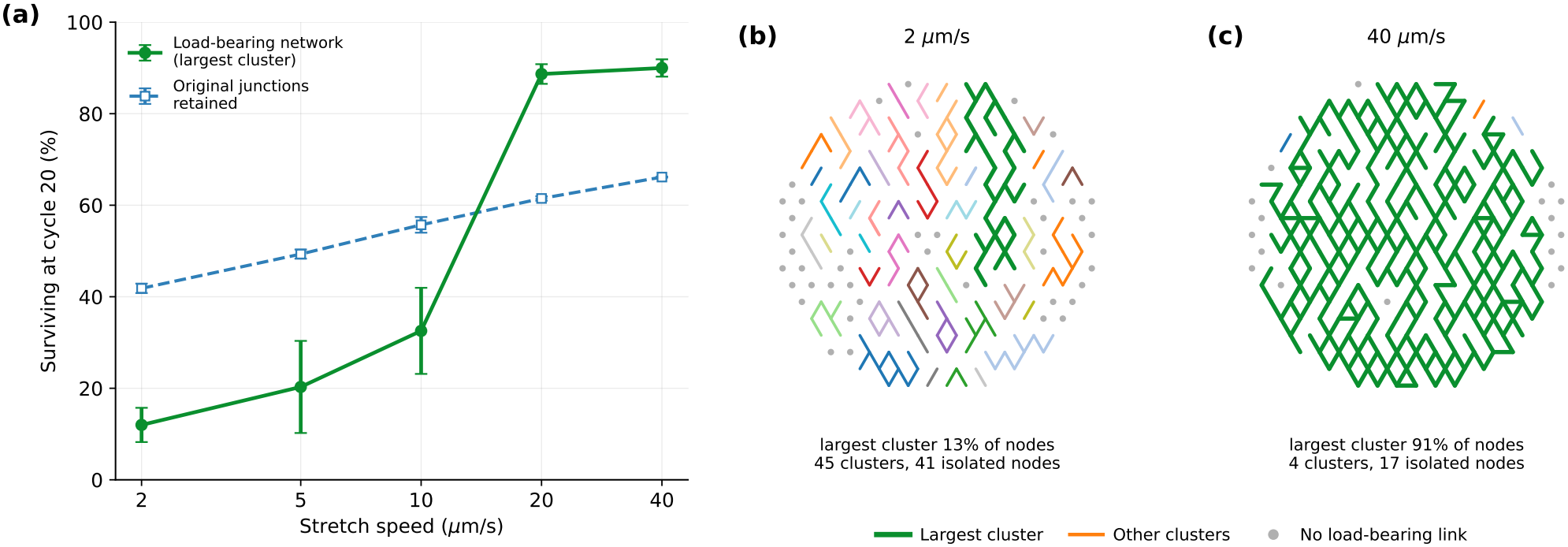
Slow stretching fragments the load-bearing network, fast stretching does not. A spectrin tetramer can transmit tension only while it is attached at both ends, so only the doubly-attached tetramers are counted; each is treated as an edge between its two actin nodes, and the largest connected component of the resulting graph is reported. **(a)** Connectivity (green) and junction retention (blue) at cycle 20 as a function of stretch speed (*n* = 3 seed-matched replicates, mean *±* s.d.). Retention declines smoothly across the whole range, whereas connectivity changes steeply between 10 and 20 *µ*m s^*−*1^ (32.5*±*9.4% against 88.7*±*2.1%) and carries its largest seed-to-seed scatter at the intermediate speeds, the signature of a connectivity threshold rather than of a gradual decline. **(b**,**c)** Spatial maps of the connected clusters at cycle 20 (single realisations at matched seed), each cluster drawn in its own colour with the largest in green; grey dots mark actin nodes left with no load-bearing link. Slow loading **(b)** leaves 45 disconnected clusters, the largest holding only 13% of the nodes, whereas fast loading **(c)** leaves the skeleton essentially whole (91% of the nodes in a single cluster). This is a topological property of the junctional network rather than a mechanical prediction: the cell-scale restoring force in the model is supplied by the affine tether, which acts on every vertex, so the simulated cell still recovers its rest shape even after the load-bearing network has fragmented.

Interpreted physiologically, the slow limit (*∼* 2 *µ*ms^*−*1^) corresponds to near-static or splenic-slit-like loading, in which deformation is slower than junctional turnover and the network fully reorganises, whereas the fast limit (*∼* 40 *µ*ms^*−*1^) corresponds to high-shear or rapid capillary transit, in which deformation outpaces turnover and the original bonds are largely preserved; the experimental 8–12 *µ*ms^*−*1^ regime lies within the transition between these extremes. This rate dependence provides a mechanistic basis for the central experimental observation that sustained (static-like) mechanical stress is more damaging to the red blood cell cytoskeleton than fast, cyclic loading.

### Sustained (static) loading removes the original junctions far faster per episode than cyclic loading

To model the static protocol we kept the network, junction kinetics and grip identical and changed only the loading history, as described above: a ≈ 1 s ramp to *λ* = 1.8, a 100 s hold at maximal extension, release, and 20 s of recovery, repeated over five episodes.

Per episode, sustained loading is far more destructive than a dynamic cycle. One 100 s hold removed 42.4 percentage points of the original junctions, leaving 57.6%, whereas a single dynamic cycle at 10 *µ*ms^*−*1^ removed only 13.2 points, leaving 86.8% (Figure 12a). Indeed a single static episode already removes about as much of the original wiring as twenty dynamic cycles do (57.6% against 55.7% retained), and after five episodes only 24.2% survived, a level the dynamic protocol does not approach within twenty cycles. Throughout, the number of bound junctions changed only slightly (1404*→* 1348), the network recovered its circular rest shape after every episode (*L*_*x*_*/L*_*y*_ ≈ 1.00), and it responded identically to the same drive in each one (peak *L*_*x*_*/L*_*y*_ = 1.75 in all five episodes), so the model accumulates no permanent strain.

**Figure 12.**
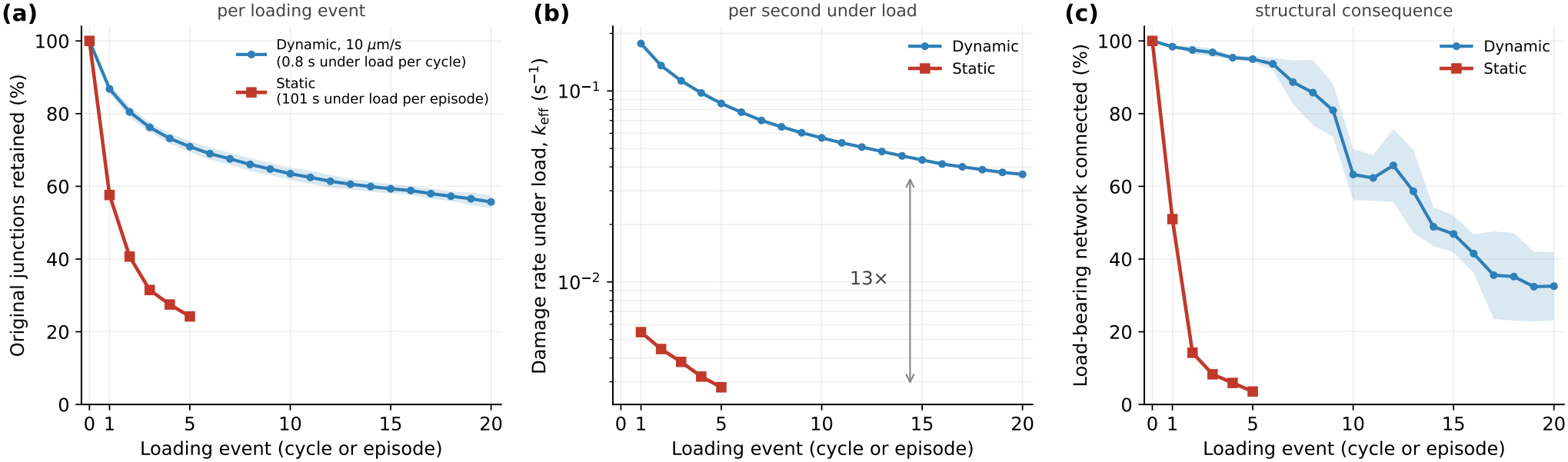
Sustained versus cyclic loading: the same loading events read three ways. **(a)** Fraction of original (cycle-0) junctions retained against loading event, for the static protocol (101 s under load per episode) and the dynamic protocol at 10 *µ*m s^*−*1^ (≈ 0.8 s under load per cycle); both start from the same reference state at event 0. Counted this way (per loading event), the static protocol is by far the more destructive. **(b)** The same data expressed as the effective first-order damage rate per second under load, *k*_eff_ (Eq. 5). The ordering reverses: cyclic loading is between 13 and 32 times more damaging per unit time at every point, the two protocols never overlapping. The reason is that stress relaxes progressively during a hold as junctions rupture, whereas each new cycle restores the peak tension. **(c)** The structural consequence, as load-bearing connectivity. After five static episodes the largest connected cluster holds 3.6% of the nodes, against 32.5% after twenty dynamic cycles; the step-like features and wider band in the dynamic curve reflect seed-to-seed variability near the connectivity threshold. Dynamic, *n* = 3 seed-matched replicates (mean *±* s.d.); static, a single realisation.

The comparison cannot, however, be reduced to the total time spent under tension, because the two protocols differ enormously in that respect: one static episode already carries 101 s of load, six times the 16 s accumulated over twenty dynamic cycles. Expressed per *second* under load the ordering reverses.

Making that statement quantitative is not simply a matter of plotting both protocols against cumulative load time, because they sample non-overlapping ranges of it: twenty dynamic cycles accumulate 16 s of load, whereas five static episodes accumulate 505 s. A curve drawn across both would interpolate between two regimes that were never sampled together. We therefore use the effective first-order damage rate of Eq. 5, which each protocol supplies on its own, so that no extrapolation between the two load-time ranges is involved.

So defined, *k*_eff_ is a damage rate normalised by exposure to force rather than by the number of loading events, and at the end of each protocol it is ≈ 2.8×10^*−*3^ s^*−*1^ for the static one against 3.7×10^*−*2^ s^*−*1^ for the dynamic one: sustained holding is about thirteen times *less* damaging per unit time (Figure 12b). It is not, however, a material constant: in both protocols it decreases as events accumulate, from 5.5 to 2.8×10^*−*3^ s^*−*1^ over the five static episodes and from 1.8×10^*−*1^ to 3.7×10^*−*2^ s^*−*1^ over the twenty dynamic cycles. The loss is therefore not first-order in cumulative load time: damage decelerates, because the most vulnerable junctions rupture first and, during a hold, because the stress itself relaxes as they do, whereas every dynamic cycle restores the peak tension. What is robust is consequently not the absolute value at any one stage but the separation between the two protocols, which persists at every point and never overlaps (a factor of 13 at the end of each protocol, rising to 32 at the first loading event). Read through the model’s own kinetics, *k*_off_(*F*) = *k*_0_ exp(*F/F*_0_), that separation corresponds to a mean load of ≈ 1.6 pN sustained during a hold against ≈ 5.4 pN during cyclic stretching: a roughly threefold difference in force produces an order-of-magnitude difference in rate, which is the proposed mechanism stated quantitatively. We treat this last inversion as an order-of-magnitude reading rather than a measurement, since it replaces the whole distribution of junction forces by a single effective value. The greater total damage of sustained loading therefore follows from its much longer duration rather than from any greater intrinsic severity.

Finally, because a sustained hold necessarily exposes the network to a far longer elapsed time, we used the matched unloaded control to separate force from time. Over the same five intervals the never-stretched control retained 85.4% of its original junctions after the first 100 s and 49.4% after 505 s, confirming that a resting network is stable on this timescale, as intended by τ_bond_ ≈ 1000 s. The loaded network fell to 57.6% and 24.2% over the same intervals, a deficit of between 25 and 33 percentage points at every episode (Figure 10d–f). Since duration, kinetics and network are matched, that excess is attributable to the applied force alone: the junction loss under sustained loading is genuinely force-driven, and not a consequence of the longer trap exposure that the static protocol entails.

The contrast becomes considerably sharper in the connectivity measure introduced above (the largest connected cluster of doubly-attached, load-bearing tetramers), which asks not how many individual junctions survive but whether the skeleton still forms a connected, load-bearing network. After five episodes the unloaded control still held 96.0% of the 253 actin nodes in a single cluster, with the number of load-bearing tetramers falling only from 632 to 332. The statically loaded network, by contrast, had fragmented: its largest cluster contained 3.6% of the nodes (9 of 253), 75 nodes were left completely isolated, and the load-bearing tetramers had fallen from 626 to 125 (Figure 10d). Connectivity collapses much faster than the junction count because a tetramer drops out of the load-bearing network as soon as it loses either one of its two junctions. Measured this way the force-driven difference is close to all-or-nothing (3.6% against 96.0%), where junction retention gives 24.2% against 49.4%. The same measure separates the two loading modes just as sharply: after five static episodes the largest cluster holds 3.6% of the nodes, against 32.5% after twenty dynamic cycles (Figure 12c).

This fragmentation is a topological property of the junctional network and should not be read as a mechanical prediction. In the model the cell-scale restoring force is supplied by the affine tether, which stands in for the constraints that the lipid bilayer and the three-dimensional cell geometry impose on the isolated skeleton; because that tether acts on every vertex, the simulated cell recovers its round rest shape and reproduces its response to the imposed drive even after the load-bearing network has broken up. The measure therefore quantifies how much of the skeleton’s own connectivity sustained loading destroys, whereas the mechanical consequence of that loss lies beyond what a tethered two-dimensional lattice can predict.

## Discussion

Our experimental results demonstrate that the mode and duration of mechanical stretching are decisive factors in RBC cytoskeletal remodeling. We observed that sustained and cyclic loading cannot be ranked without stating the basis of comparison: per episode the sustained hold is the more damaging, whereas per unit time repeated cycling is. This is not a contradiction but a signature of how the skeleton carries load. This phenomenon can be explained through the lens of molecular rearrangement within the actin-spectrin network, where the loading mode dictates the rate of junctional dissociation.^3^

The accelerated loss of deformability under static stretching suggests a fundamental shift in the cytoskeletal architecture. Our finding that static stretching leads to a more rapid loss of deformability than dynamic cycles aligns with the duality of cytoskeletal dynamics proposed by *Fai et al*.^23^ They noted that the presence of dynamics can either enhance or deficient the spectrin network depending on the stress type. In our case, the intermittent relaxation in the dynamic group likely promotes ‘enhanced’ network states (re-association), whereas the sustained load in the static group favors ‘deficient’ states by locking the network into non-load-bearing configurations.

In the spectrin-level model of *Li et al*.^24^, the mechanical integrity of the RBC is governed by the entropic elasticity of the spectrin links, and the cytoskeleton is treated as a dynamic assembly in which spectrin-actin junctions continuously dissociate and re-associate, driven by metabolic and thermal fluctuations. We propose that sustained static tension suppresses these inherent fluctuations, forcing the network into configurations that deviate from its equilibrium energy states. While intermittent relaxation in the dynamic group allows for a partial “healing” or return to the native configuration, continuous stress facilitates the re-association of nodes into ‘non-load-bearing’ or ‘non-stressed’ links as the network seeks a new thermodynamic equilibrium^3,8^. These links, while structurally present, represent a disruption in the junction complexes, effectively shifting the cytoskeleton toward a less resilient, more plastic state.

The differential responses observed at varying stretching speeds further highlight the viscoelastic complexity of the RBC. The greater deformation achieved under slower stretching reflects the time-dependent nature of protein unbinding kinetics. At high speeds, the cytoskeleton behaves more rigidly as a protective mechanism called the “strain-hardening” effect, which prevents catastrophic membrane failure during rapid physiological transits^25^.

Our coarse-grained simulations provide a direct, molecular-scale correlate of this picture and tie these observations to a single mechanism. In the model, a junction that ruptures under load is not restored as the same molecular link: the crosslinker is re-randomised before re-binding, so the original, load-bearing link is replaced by a new, initially unstressed one, and the fraction of junctions retaining their original partners decays irreversibly while the lattice topology is largely preserved (Figure 9). This progressive replacement is precisely the accumulation of ‘non-load-bearing’ links invoked above, now quantified directly. Critically, the model reproduces the experimental rate dependence: slower stretching leaves force-sensitive junctions more time to unbind and re-bind, generating more remodelling and fewer surviving original junctions, whereas faster stretching preserves the native connectivity (Figure 10a–c). This reconciles two experimental observations that might otherwise appear contradictory: the higher instantaneous deformability measured at the lowest dynamic speed (8 *µ*m/s; Figure 2) corresponds, in the model, to a network that has been more extensively remodelled into compliant, non-load-bearing configurations, while the very same excess of remodelling is what renders sustained (static) loading, the slow-rate limit, the most damaging over long times. The simulations thus unify the rate-dependent, instantaneous deformability response and the duration-dependent, cumulative loss of resilience under one underlying process: force-driven replacement of load-bearing junctions.

They also reproduce the duality found experimentally, and do so quantitatively. Per loading episode the modelled network loses 42.4 percentage points of its original junctions in a single 100 s hold against 13.2 in one dynamic cycle, a ratio of 3.2 that closely matches the probe-corrected experimental ratio of ≈ 3.1. Per second under load the model reverses in the same direction as the experiment, though by a larger margin (about thirteen-fold in the model against five- to six-fold in the measurements, as expected for a two-dimensional skeleton stripped of the bilayer). The mechanism is identical in both: during a hold the stress relaxes progressively as junctions rupture, so the damage rate decays within the episode, whereas each new dynamic cycle restores the peak tension and with it the full rupture rate. This reversal is consistent with independent evidence from amplitude-modulated electrodeformation, in which human red blood cells subjected to cyclic loading lost more deformability than cells held under static deformation at the same maximum load and for the same time at maximum load^26^. That such different techniques converge on the same ordering supports our interpretation that the repeated re-establishment of peak tension, rather than the accumulated time under load, is what drives the loss.

Building upon our previous characterization of RBC fatigue under cyclic loading^13^, the present study demonstrates that sustained static stress triggers an accelerated transition to a plastic state that is a shift captured and quantified through GMM analysis. This suggests that the RBC cytoskeleton’s capacity for junctional recovery is significantly impaired under continuous load compared to repetitive cycles. While we previously attributed the loss of deformability to a general viscoelastic decay over multiple cycles^13^, our current findings refine this mechanism by identifying the re-establishment of peak tension, rather than its mere continuity, as the primary driver of structural failure per unit time. Under sustained load, the absence of intermittent relaxation periods likely prevents the actin-spectrin network from dissipating accumulated strain energy, effectively forcing the junctional complexes into permanent ‘non-load-bearing’ configurations^3,24^.

Furthermore, the morphological transformations quantified via GMM analysis provide direct optical evidence of this internal reorganization. Given the high transparency of RBCs, the observed shifts in internal density and central brightness serve as macroscopic signatures of hemoglobin and cytoskeletal redistribution. The formation of protrusion-like dark regions and increased central brightness suggest a localized accumulation of cytoskeletal mass toward stress points, reflecting a loss of network homogeneity. As shown in image-based simulations of the spectrin scaffold^23^, such topological irregularities directly correlate with diminished mechanical resilience. Especially in older RBCs, this redistribution leads to ellipsoidal transformations that signal a terminal loss of harmonic deformation^15^. Consequently, we conclude that what governs cytoskeletal ageing is not the accumulated duration of loading but how often peak tension is re-established: an uninterrupted hold inflicts more damage per episode simply because it lasts longer, yet far less damage per second than the same time spent cycling.

Two limitations of the model deserve emphasis. First, although sustained loading removes the majority of the original junctions, the network re-establishes a comparable fraction of its original *connections* under both loading modes, because a spectrin tetramer that has lost a junction lies adjacent to the same actin nodes and is frequently re-connected to them by a new crosslinker. The model therefore supports the proposed mechanism in the specific sense invoked here (the original, load-bearing link is lost and replaced by a new, initially unstressed one), rather than implying wholesale destruction of network topology.

Second, the two-dimensional skeleton does not by itself reproduce the macroscopic stiffening seen experimentally: under an identical imposed drive the modelled network deformed to the same extent in the first and fifth static cycles. This indicates that the loss of deformability measured in the cell requires physics beyond the isolated spectrin–actin lattice (most plausibly its coupling to the lipid bilayer and the three-dimensional geometry of the cell), while the junctional remodelling quantified here supplies the molecular substrate on which that loss is built.

Consistent with this, single-cell fatigue experiments show that the change in membrane shear modulus over repeated loading cycles tracks a progressive loss of membrane surface area and depends on cell shape, biconcave cells stiffening monotonically while cup-shaped cells soften or stabilise^27^. Neither surface-area loss nor the cup-to-biconcave transition is available to a two-dimensional lattice of fixed area, which is consistent with the absence of stiffening in our simulations.

## Conclusion

In this study, we demonstrated that the mode and duration of mechanical stretching have a significant impact on the structural dynamics of the red blood cell cytoskeleton. Our findings indicate that sustained and cyclic loading damage the cytoskeleton through the same molecular process but with opposite rankings depending on the basis of comparison: a single sustained episode is the more destructive, while an equal duration spent cycling is more destructive still. We propose that this accelerated decay is driven by the increased formation of non-load-bearing, non-stressed cytoskeletal links, which effectively shift the spectrin-actin network toward a more plastic and less resilient state. This mechanism suggests that while intermittent relaxation allows the network to partially preserve its native topology, continuous stress forces the junction complexes into configurations that deviate from their equilibrium energy states. Furthermore, the implementation of Gaussian Mixture Model analysis provided a robust framework to quantify the morphological and internal density shifts associated with these mechanical transitions. These alterations in mechanical properties could have important physiological implications, particularly in microcirculatory pathologies or artificial environments where RBCs are subjected to prolonged mechanical forces. Understanding this time-dependent behavior contributes to our broader knowledge of cellular biomechanics and may inform the design of diagnostic tools or therapeutic approaches targeting cell deformability.

## Data Availability

The datasets used and/or analyzed during the current study are available from the corresponding author on reasonable request.

## Author Contributions

T.P. initiated the study. T.P., S.S. and A.K. carried out the experiments. T.P., A.I., S.S., A.K. and B.A. analyzed the results. T.P.,

A.K. and G.A. performed the simulations. T.P. wrote the paper, all authors reviewed the paper.

## Supplementary Information

**Figure S1.**
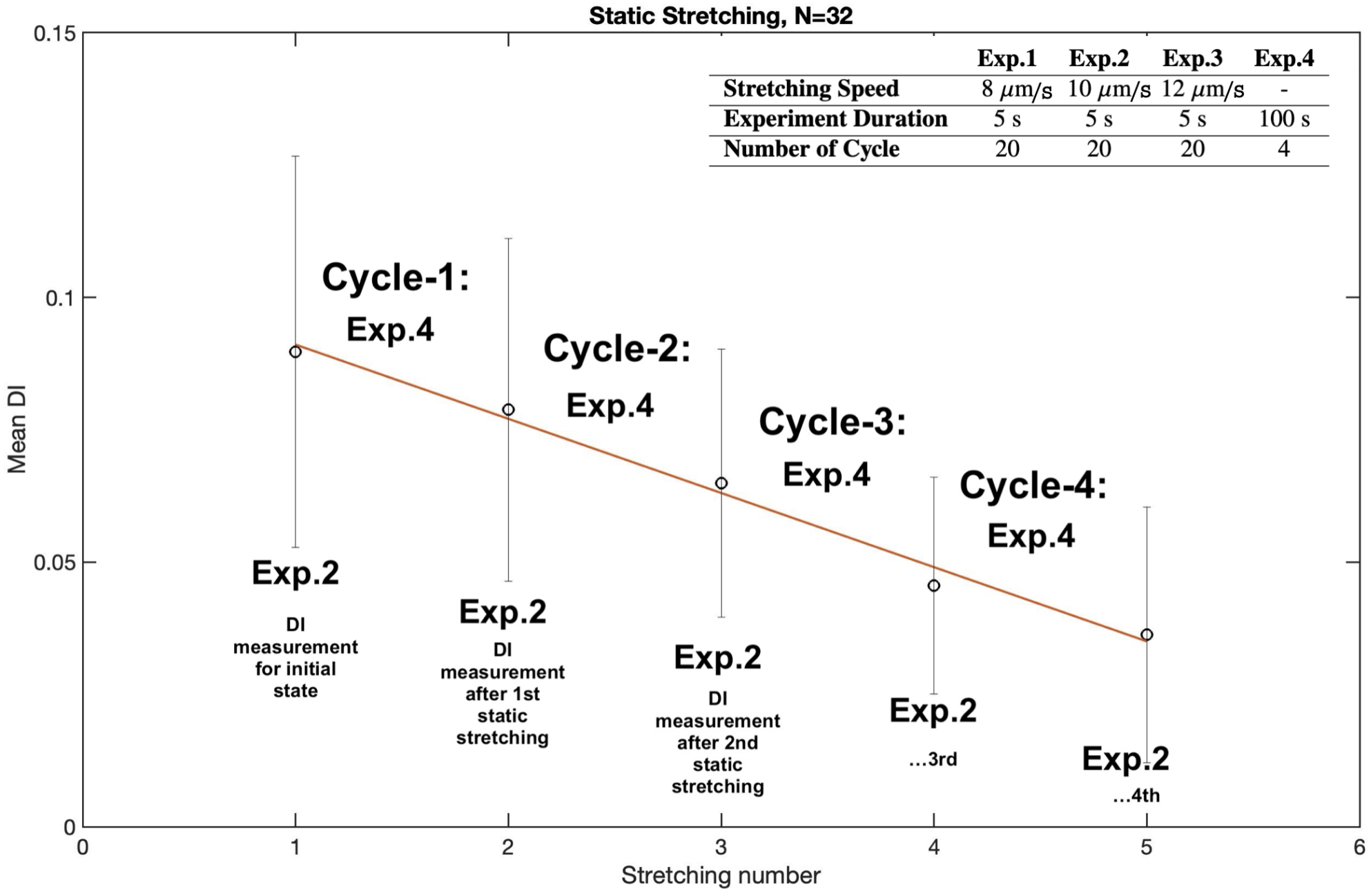
Explanations of the experiment cycles on DI graph for static stretching group. Each node demonstrates the conducted experiment for DI measurement which is Exp.2 (with stretching speed 10 *µm*/s)

**Figure S2.**
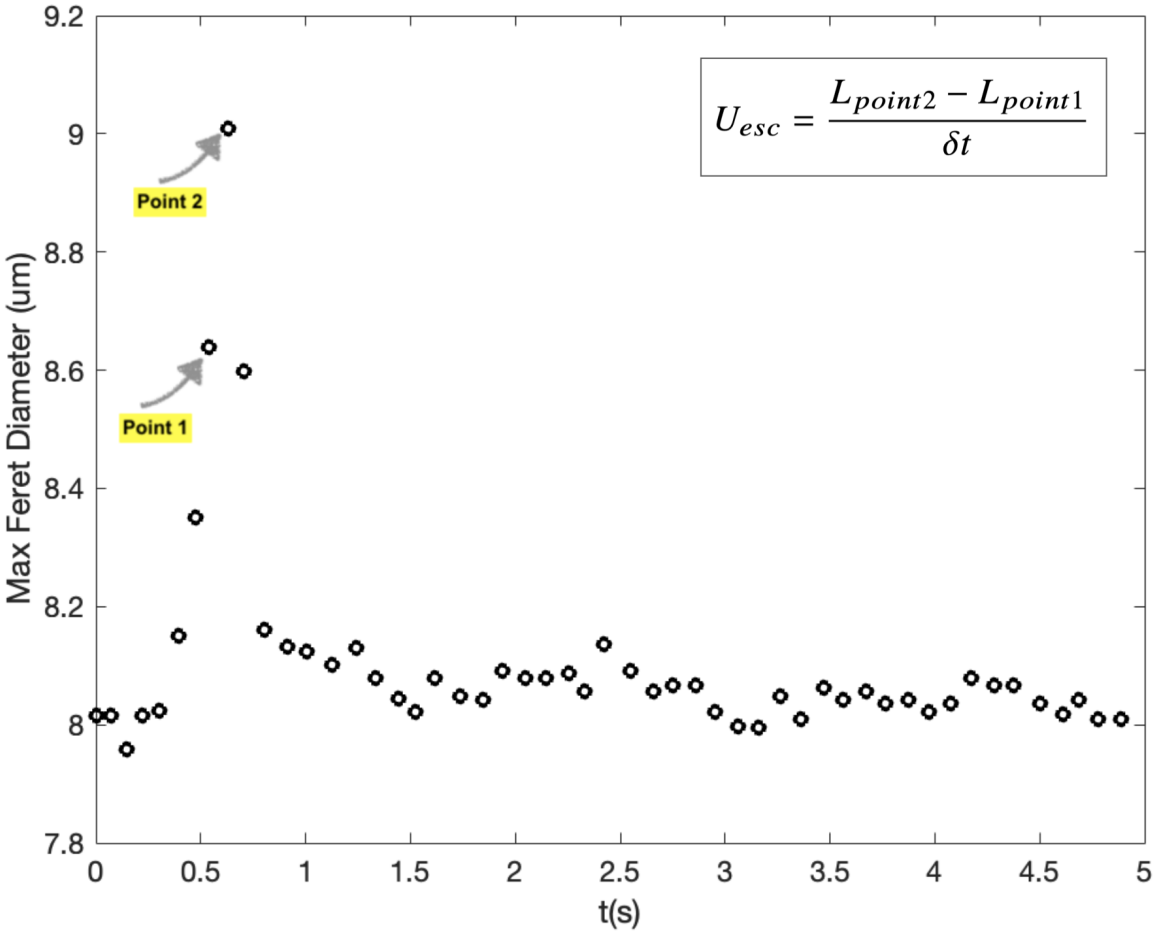
Definition of the escape speed is the difference in lengths of the cells corresponding to the two points (Point 1 and Point 2) in the graph divided by the associated time interval, *δt*.

**Figure S3.**
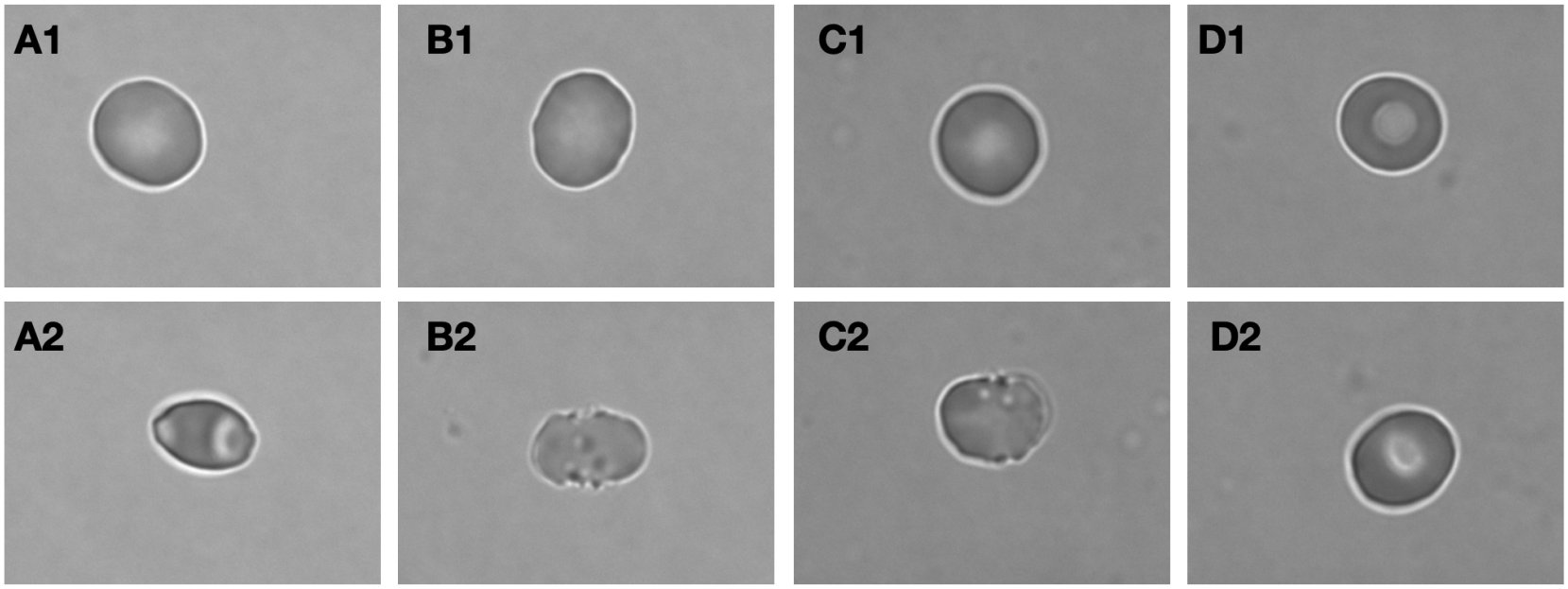
Morphological change of 4 different RBCs after 4 times exposed to static stretching. The images in the first row, a1-d1), indicated the cells initial conditions, the images in the second row, a2-d2), indicate the cells after exposed to 4-times static stretching.

